# A systematic screen uncovers a new regulator of the peroxisomal and mitochondrial fission factor Mdv1

**DOI:** 10.64898/2026.12.16.774515

**Authors:** Olga Beresh, Rosario Valenti, Selva Turkolmez, Hadar Meyer, Yeynit Asraf, Yoav Peleg, Meital Kupervaser, Ewald H. Hettema, Einat Zalckvar, Maya Schuldiner

## Abstract

Peroxisomes are dynamic organelles important for cellular metabolism. Maintaining optimal peroxisome abundance is critical, as dysregulation leads to metabolic imbalance linked to severe pathologies. While the core pathways governing peroxisome abundance -biogenesis, fission, and selective peroxisomal degradation (pexophagy) -are well-studied, regulators of these processes remain largely unknown. To uncover novel regulatory mechanisms, we employed a high-throughput, microscopy-based whole-genome screen in *Saccharomyces cerevisiae*. Of the genes whose deletion affected peroxisome abundance, we focused on the previously uncharacterized protein Yil046w-a, which we named *PPY1* (<u>P</u>eroxisomal <u>p</u>rotein affecting d<u>y</u>namics 1), and identified it as a dually localized (peroxisomal and mitochondrial) membrane microprotein. We show that Ppy1 is associated with Mdv1, a core component of the peroxisomal and mitochondrial fission machinery, and impacts its abundance. Our data support a model in which Ppy1 regulates peroxisome abundance through Mdv1. More globally, our work demonstrates how microproteins can regulate the activity of cellular machinery.

## Introduction

Peroxisomes are highly versatile organelles that play a central role in cellular metabolism and homeostasis (Wanders et al. 2023; Kumar et al. 2024). They are key sites of fatty acid metabolism, carrying out both α- and β-oxidation, and are essential for maintaining cellular redox balance (Wanders and Waterham 2006; Fransen et al. 2012; DiGiovanni et al. 2025). Their importance is highlighted by the severe, often lethal consequences of peroxisomal dysfunction in humans, as seen in peroxisomal biogenesis disorders such as Zellweger spectrum diseases (Braverman et al. 2016; Wanders et al. 2023).

To ensure proper and adaptive function, cells respond to environmental cues by regulating peroxisome number, morphology, and activity to meet changing metabolic demands (Smith and Aitchison 2013). Notably, maintaining appropriate peroxisome abundance is important for cellular homeostasis, as peroxisome biogenesis and degradation must be coordinated to meet metabolic demands and maintain redox balance (Wang et al. 2015). Consistent with this, perturbations in peroxisome number, dynamics, and function have been implicated in a wide range of pathological conditions, including metabolic diseases, neurodegenerative disorders, and cancer, as well as in cellular and organismal aging and reduced stress resilience (Zalckvar and Schuldiner 2022; Sharma et al. 2026). Emerging evidence further suggests that peroxisome abundance is tightly coordinated with cellular metabolic state and signaling pathways, influencing processes such as inflammation, stress responses, and metabolic rewiring (He, Dean, and Lodhi 2021). Together, these observations highlight the importance of precise regulation of peroxisome homeostasis for maintaining cellular and organismal health.

Peroxisome abundance is tightly controlled through the coordination of multiple cellular processes. These include *de novo* biogenesis, in which new organelles are formed (Kumar et al. 2024; Sugiura 2025); growth and division through fission (Carmichael, Islinger, and Schrader 2022; Subramani, Shukla, and Farre 2023); selective degradation via pexophagy (Germain and Kim 2020); non-selective turnover through bulk autophagy (Vargas et al. 2023; Kotani and Nakatogawa 2026); and inheritance during cell division, which ensures proper distribution of peroxisomes between mother and daughter cells (Knoblach and Rachubinski 2016). Biogenesis and fission expand the peroxisome population, whereas autophagy-related pathways reduce peroxisome number when peroxisomes are damaged, superfluous, or metabolically unnecessary (Mahalingam et al. 2021). In parallel, inheritance mechanisms prevent the loss of peroxisomes during cell division, maintaining organelle continuity across generations (Knoblach and Rachubinski 2016).

Although the molecular machinery underlying peroxisome biogenesis, division, and turnover is well characterized, the regulatory mechanisms that coordinate these processes remain poorly understood. For example, it remains unclear whether and how cells sense peroxisome number and which proteins promote or restrain peroxisome formation, division, and degradation as cellular demands change.

To uncover such regulators, we used the genetically tractable budding yeast *Saccharomyces cerevisiae* (from hereon, yeast) to identify factors that affect peroxisome abundance and determine which processes they influence. Using a genome-wide genetic approach under conditions that promote peroxisome turnover, we identified several candidate regulators affecting peroxisomal number, including two previously uncharacterized proteins. We identified Yor292c as an endosomal multipass membrane protein, which we named Emm1 (Endosomal Multipass Membrane protein 1), and Yil046w-a as a 54-amino-acid peroxisomal membrane microprotein, which we named Ppy1 (Peroxisomal protein affecting dynamics 1). Focusing on Ppy1 revealed that it associates with the peroxisome fission machinery, and does not appear to act through canonical pathways of peroxisome biogenesis or degradation. Together, our findings support a model in which Ppy1 affects peroxisome abundance by regulating the abundance of the fission factor Mdv1.

## Results

### A genome-wide screen identifies novel regulators of peroxisomal abundance

Peroxisomal abundance is tightly regulated to coordinate peroxisome number with cellular metabolic demands. To identify novel regulators of peroxisome abundance in the yeast *S. cerevisiae*, we sought a condition in which defects in biogenesis, fission, or autophagic degradation would result in detectable changes in peroxisome number.

We took advantage of the enhanced turnover of peroxisomal membrane structures in *Δpex1* cells (Nuttall, Motley, and Hettema 2014). When combined with nitrogen starvation, deletion of *PEX1* led to a marked reduction in the number of fluorescent puncta labeled with the peroxisomal membrane marker Pex3–mNeonGreen (mNG) due to enhanced pexophagy (Fig. 1A). This provided a sensitized background with low peroxisome abundance, in which perturbations that increase peroxisome number could be easily detected. Therefore, we reasoned that mutants displaying increased peroxisome abundance under these conditions could identify positive regulators of general autophagy and pexophagy, as well as negative regulators of peroxisome biogenesis and fission.

**Figure 1:**
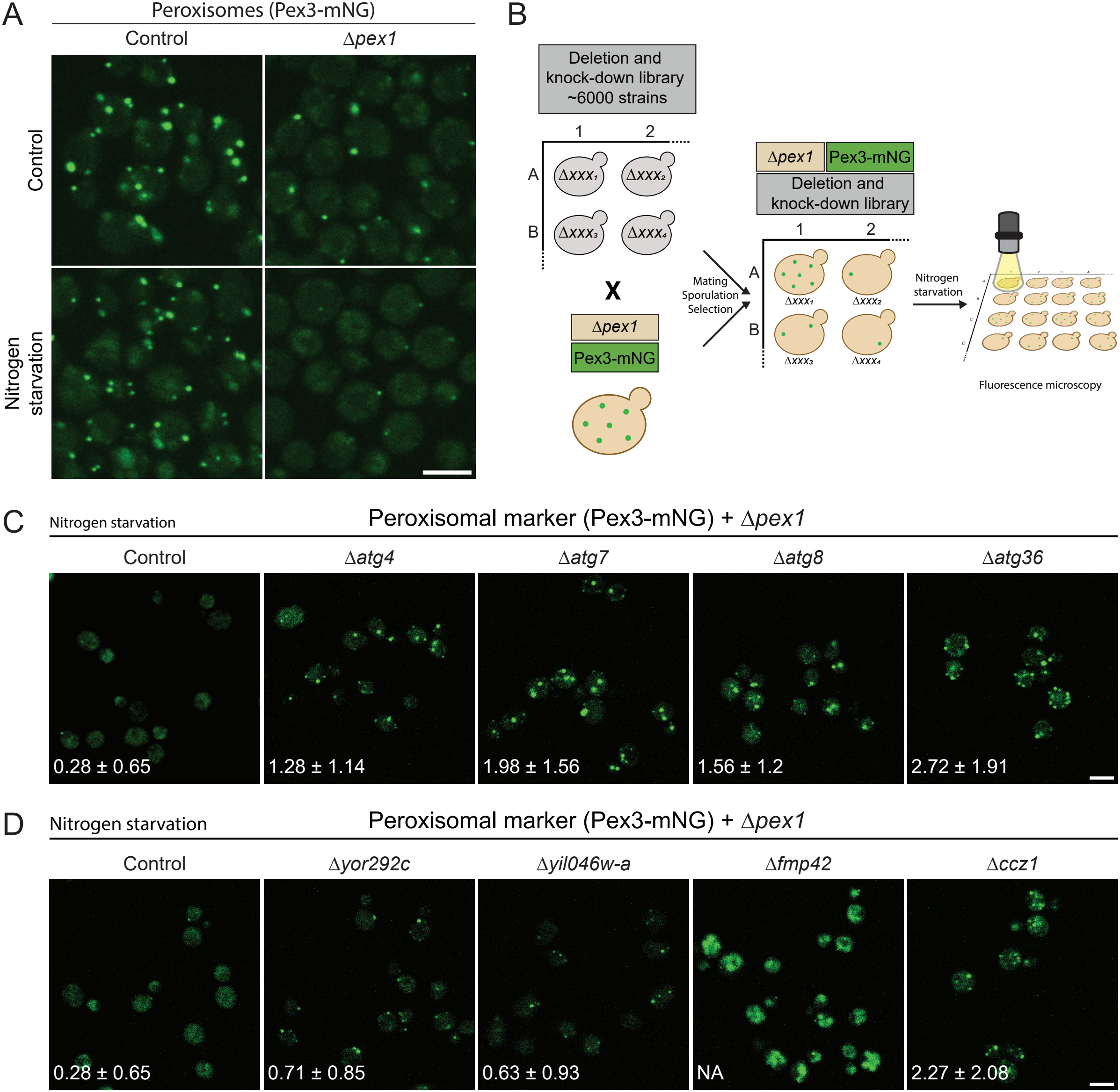
A systematic high-content screen identifies candidate regulators of peroxisomal abundance. **(A)** Representative fluorescence microscopy images of control and *Δpex1* cells expressing the peroxisomal membrane marker Pex3-mNeonGreen (Pex3-mNG). Cells were imaged after growth for 4 hours of growth in SD complete or after 6 hours of nitrogen starvation (SD-N). Scale bar, 5 µm. **(B)** A schematic diagram of the screening process. A genome-wide genetic screen was conducted to identify potential effectors of peroxisomal abundance. An enhanced pexophagy model harboring a deletion of *PEX1* and a green peroxisomal marker (Pex3-mNG) was introduced into the genome-wide deletion (Giaever et al., 2002) and DAmP hypomorphic allele (Breslow et al., 2008) collections. The final library was imaged after 6 hours of nitrogen starvation (SD-N), and potential peroxisomal abundance regulators were identified. **(C,D)** Representative fluorescence images of deletion strains lacking known autophagy or pexophagy proteins **(C)** or candidate peroxisomal abundance regulators identified in the screen **(D)**. The mean number of peroxisomes per cell ± standard deviation (SD) is written on each image. The analyzed strains, *Δatg4, Δatg7, Δatg8, Δatg36, Δyor292c, Δyil046w-a, Δfmp42,* and *Δccz1,* all displayed elevated peroxisomal numbers. Peroxisome numbers could not be reliably quantified in *Δfmp42* cells due to the difficulty in distinguishing individual peroxisomes; therefore, no numerical value is provided for this strain (NA). Scale bars, 5 µm.

To systematically identify such regulators, we introduced the *Δpex1* background together with a fluorescent peroxisomal marker into a collection of nearly 6000 strains of *S. cerevisiae*. This collections (hereafter named “library”), is comprised approximately 5,000 strains, each carrying a deletion of a different nonessential gene (Giaever et al. 2002), and approximately 1,000 strains, each carrying a hypomorphic allele of a different essential gene (Breslow et al. 2008).

We then used automated high-throughput fluorescence microscopy to identify strains with more peroxisomes after nitrogen starvation than the control strain, which expressed Pex3–mNG and carried only the shared *PEX1* deletion (Fig. 1B).

We expected that deletion of the core autophagy genes such as *ATG4*, *ATG7*, or *ATG8* would impair autophagic clearance, leaving more Pex3–mNG puncta visible after starvation (Noda et al. 2024). We expected a similar microscopy phenotype upon deletion of *ATG36*, which encodes the receptor that targets peroxisomes for selective autophagic degradation (Motley, Nuttall, and Hettema 2012). As expected, all four deletion strains displayed more peroxisomes than the *Δpex1* control (Fig. 1C), providing internal validation of the screen. We also found that the mean number of Pex3–mNG puncta per cell was higher in *Δyor292c, Δyil046w-a*, and *Δccz1* cells than in the control. Pex3–mNG fluorescence was diffuse in *Δfmp42* cells, so the puncta count was recorded as NA (Fig. 1D). We independently reconstructed and retested the four candidate deletion strains to confirm the screening phenotypes. Hence our screen uncovered four new affectors of peroxisome abundance not previously characterized.

### Cells lacking *YIL046W-A*, *YOR292C*, or *FMP42* retain bulk autophagic activity

To determine whether impaired bulk autophagy could explain the increased peroxisome abundance in *Δyor292c*, *Δyil046w-a*, and *Δfmp42* cells, we examined mCherry–Atg8 processing and localization (Fig. 2A). Atg8 is a small ubiquitin-like protein required for both bulk and selective autophagy (Kumeta et al. 2010). In *S. cerevisiae*, Atg8 associates with autophagic membranes through conjugation to phosphatidylethanolamine (PE) and contributes to phagophore expansion and maturation (Metur and Klionsky 2024). Because the vacuolar fusion protein Ccz1 has an established role in autophagosome–vacuole fusion (C. W. Wang et al. 2002; Gao et al. 2018), we used the *Δccz1* strain recovered in the screen as a positive control for impaired autophagic flux.

**Figure 2:**
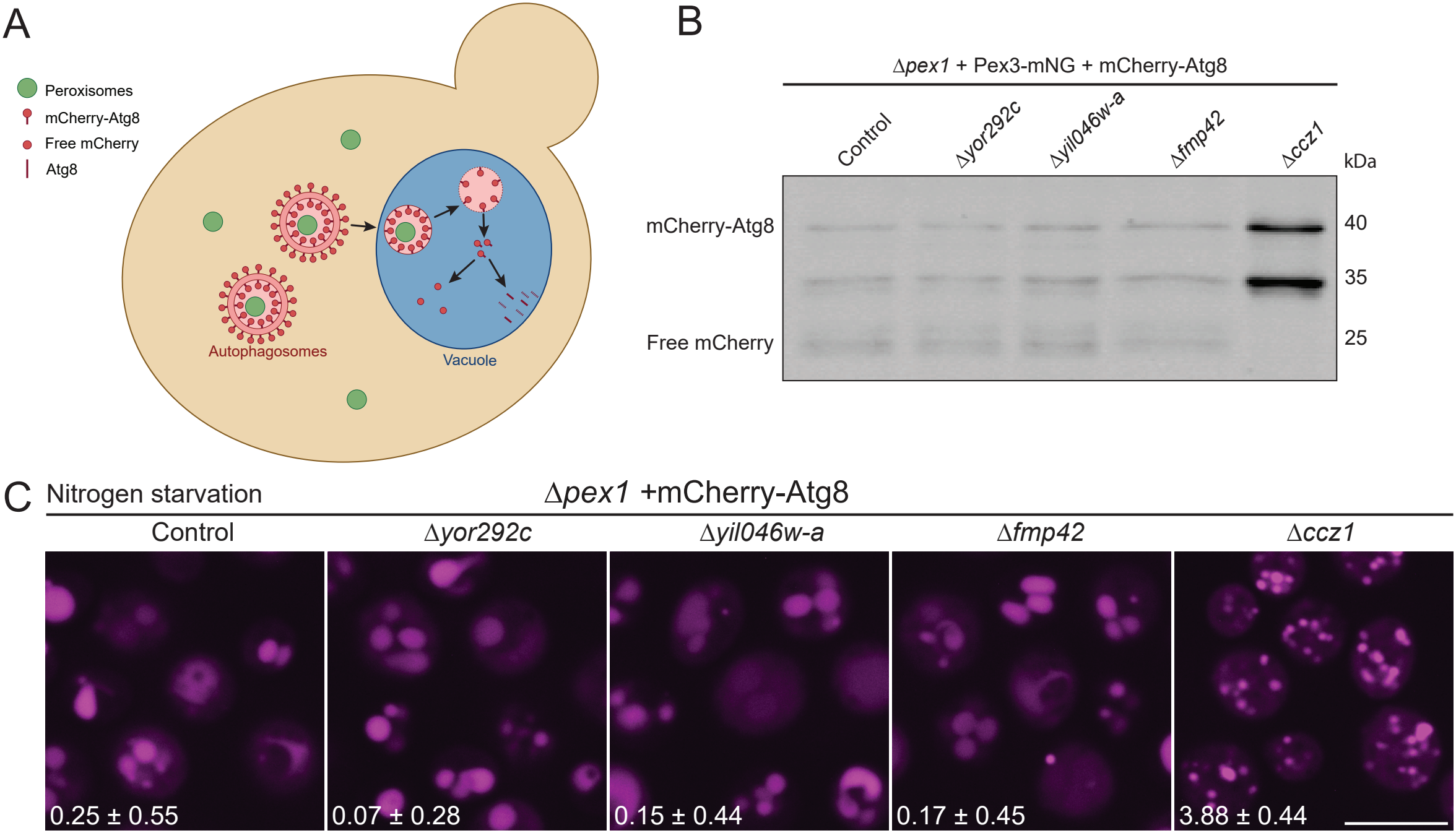
Evaluation of general autophagy in candidate regulators of peroxisomal abundance. **(A)** Schematic of the mCherry–Atg8 assays used to monitor autophagic flux by western blotting or microscopy. Free mCherry serves as a readout of mCherry–Atg8 processing. **(B)** Representative anti-mCherry western blot of the indicated strains after 4 h of nitrogen starvation (SD-N). Full-length mCherry-Atg8 and free mCherry are indicated. The experiment was performed in three independent biological replicates with similar results. **(C)** Representative fluorescence microscopy images of mCherry-Atg8 in the indicated strains following 6 h of nitrogen starvation (SD-N). Values show the mean ± standard deviation (SD) of the number of discrete mCherry–Atg8 puncta per cell. Puncta were scored in 100 cells per field across nine fields of view per strain. Diffuse vacuolar fluorescence was excluded from the counts. Scale bar, 5 µm. In (B) and (C), the control and deletion strains shared the Δ*pex1* background and expressed Pex3–mNG and mCherry–Atg8.

During autophagy, Atg8-positive autophagosomes fuse with the vacuole. Atg8 delivered to the vacuolar lumen is degraded, while free mCherry is relatively stable and accumulates, providing a readout of autophagic flux (Klionsky et al. 2021). Western blot analysis detected free mCherry in all three candidate mutants. However, as expected, in the *Δccz1* positive control, free mCherry was below the detection limit (Fig. 2B).

To complement the processing assay, we used Enhanced Resolution (SoRa) fluorescence microscopy to count discrete mCherry– Atg8 puncta in each strain (for each strain we scored 100 cells in each of nine fields of view resulting in 900 cells per strain). Diffuse vacuolar fluorescence was excluded from the counts. Discrete puncta were infrequent in the control and in *Δyor292c*, *Δyil046w-a*, and *Δfmp42* cells, whereas *Δccz1* cells showed a pronounced accumulation of puncta (Fig. 2C). This accumulation, together with the lack of detectable free mCherry, was consistent with impaired autophagic flux in *Δccz1* cells. The detection of free mCherry and the low puncta counts in *Δyor292c, Δyil046w-a*, and *Δfmp42* cells indicated that bulk autophagy remained active under the conditions tested and therefore is probably not the underlying cause of the change in peroxisome number observed in these strains.

### A high content screen identifies Yor292c as an endosomal protein and Yil046w-a as a novel peroxisomal membrane microprotein

Having found that bulk autophagy remained active in the three remaining mutants under these conditions, we next asked whether any of these proteins might act directly at peroxisomes by examining their subcellular localization. Fmp42 has previously been reported to localize to mitochondria and the vacuole(Logan et al. 2008; Wiederhold et al. 2009) which suggested an indirect effect on peroxisome number. However, Yor292c and Yil046w-a both had punctate distribution in the cell leading us to explore whether they were uncharacterized peroxisomal proteins.

We first tested if they colocalized with a peroxisomal marker and found that indeed Yil046w-a did (Fig. 3A), yet Yor292c did not.

**Figure 3:**
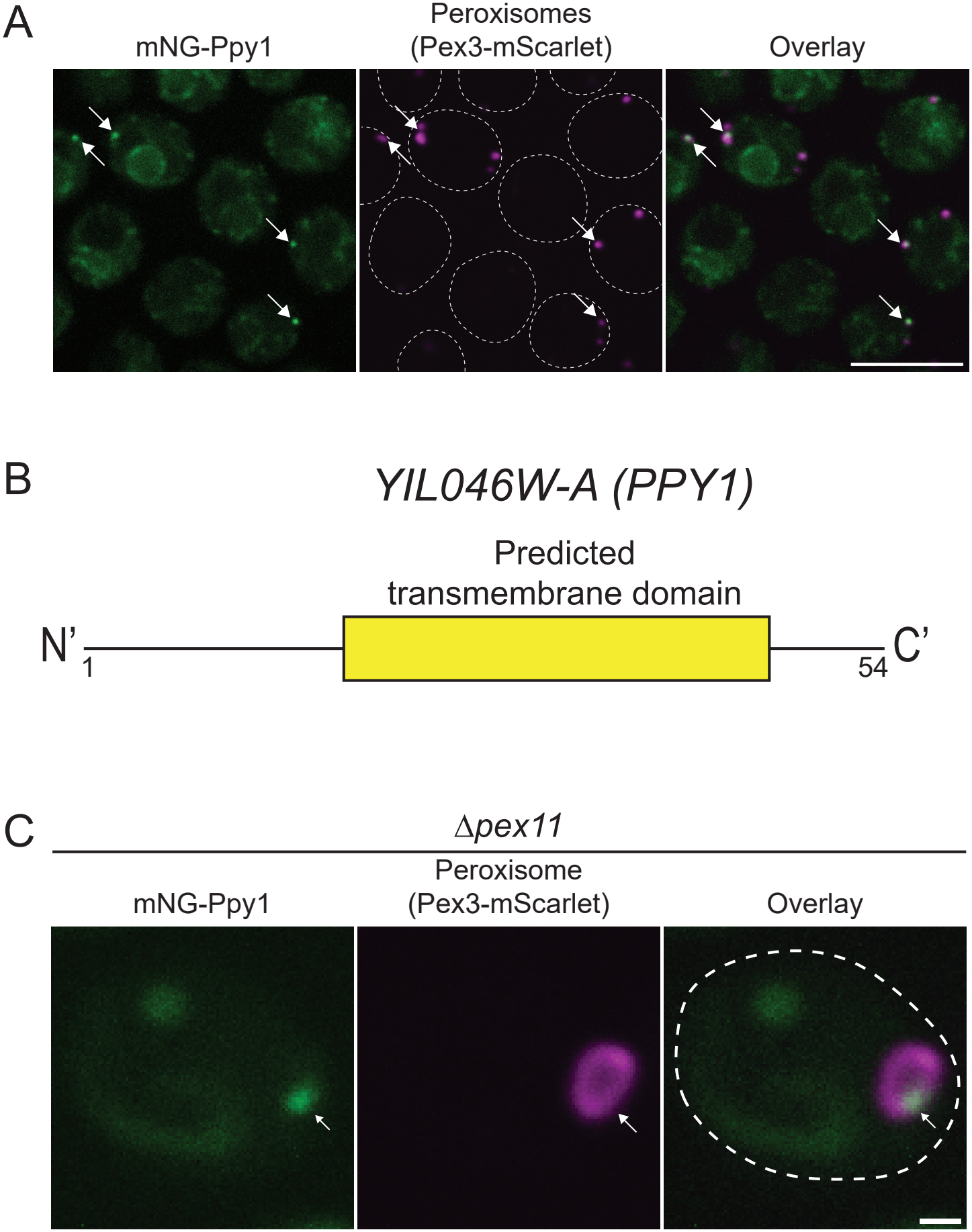
Ppy1 localizes to a discrete region of the peroxisomal membrane. **(A)** Representative fluorescence microscopy images of cells co-expressing mNG-Ppy1 and the peroxisomal marker, Pex3-mScarlet. Arrows indicate mNG-Ppy1 puncta that colocalize with peroxisomes. Dashed lines indicate cell boundaries. Scale bars, 5 µm. **(B)** Schematic representation of the 54-amino-acid Ppy1 microprotein and its predicted transmembrane domain. **(C)** Representative fluorescence microscopy images of *Δpex11* cells co-expressing mNG-Ppy1 and Pex3-mScarlet. Cells were grown for 20 h in oleate-containing medium as the sole carbon source to enlarge the peroxisomes and enable assessment of the sub-peroxisomal localization of Ppy1. Arrows indicate the discrete Ppy1-enriched region of the peroxisomal membrane. Scale bars, 500 nm.

To define the localization of Yor292c we therefore performed a second high content screen. We integrated GFP–Yor292c into a collection of strains each expressing a protein that localized to puncta when tagged at its N terminus with mCherry to systematically assess colocalization with markers of multiple organelles. We found that Yor292c strongly colocalized with the endosomal markers Vps21 and Vps27. We also observed partial signal overlap with the peroxisomal markers Pex3 and Pex11 and the mitochondrial markers Fzo1 and Gem1 (Fig. S1). This partial overlap did not establish a distinct peroxisomal or mitochondrial localization; Yor292c’s predominant distribution was endosomal and vacuolar.

Since it was peroxisomal, we focused on *YIL046W-A*, which encodes a 54-amino-acid microprotein containing a predicted transmembrane domain (Fig. 3B). Based on its peroxisomal localization and its effect on peroxisome abundance, we named the protein Ppy1 (Peroxisomal protein affecting dynamics 1). To determine whether the predicted trans-membrane domain indeed localizes Ppy1 to the peroxisomal membrane, we took advantage of an established system in which deletion of the peroxisomal fission factor *PEX11*, together with growth in oleate-containing medium, results in enlarged peroxisomes that enable improved spatial resolution of peroxisomal protein localization (Erdmann and Blobel 1995; Yifrach et al. 2022; Fig. S2). Under these conditions, Ppy1 colocalized with the membrane marker Pex3 (Fig. 3C), rather than displaying the distribution observed for peroxisomal matrix proteins (Fig. S2). Notably, Ppy1 was not distributed uniformly around the peroxisomal membrane, but instead was concentrated within a discrete membrane region. This distribution differed from that of peroxisomal membrane proteins that localize throughout the membrane (Fig. S2). However, such non-uniform membrane distribution has previously been observed for a small subset of peroxisomal membrane proteins (Yifrach et al. 2022).

These results support the identification of Ppy1 as a previously uncharacterized peroxisomal membrane microprotein.

### Ppy1 does not substantially affect peroxisome biogenesis or pexophagy

To determine how Ppy1 affects peroxisome abundance, we first asked whether it influences peroxisome biogenesis. We used a previously established Pex3 depletion–induction assay in which Pex3, a central biogenesis factor, is first depleted to eliminate existing peroxisomes and then re-expressed (Thoms et al. 2012). Following Pex3 induction, we monitored the appearance of new peroxisomes over time by tracking puncta labeled with the peroxisomal matrix marker mCherry–SKL (Fig. S3A). As a negative control, we deleted *PEX12*, an essential peroxisome biogenesis factor (Albertini et al. 2001). As expected, *Δpex12* cells showed a strong impairment in peroxisome formation following *PEX3* induction. In contrast, following *PEX3* induction, new peroxisomes appeared with similar kinetics in *Δppy1* and control cells. These results suggest that loss of Ppy1 does not affect the rate of peroxisome biogenesis under these conditions.

We next asked whether Ppy1 affects pexophagy by fluorescently tagging, the selective pexophagy receptor, Atg36 (Motley, Nuttall, and Hettema 2012). Deletion of *PPY1* did not detectably alter Atg36 abundance or localization under nitrogen-starvation conditions (Fig. S3B).

Altogether, the increased peroxisome abundance observed in *Δppy1* cells does not appear to result from a major defect in peroxisome biogenesis or pexophagy.

### The mitochondrial and peroxisomal fission factor Mdv1 is enriched in Ppy1 pulldowns

To further characterize the molecular function of Ppy1, we sought to identify proteins that co-purify with it. We performed immunoprecipitation followed by mass spectrometry (IP-MS) using both N-terminally (GFP-Ppy1) and C-terminally (Ppy1-GFP) tagged Ppy1. To identify proteins preferentially recovered with Ppy1, we compared each Ppy1 pull-down with those of two baits from distinct peroxisomal subcompartments: the peroxisomal matrix protein Fox2 (Hiltunen et al. 1992; Rosenthal et al. 2020) and the peroxisomal membrane protein Pex15 (Elgersma et al. 1997) (Fig. 4A). Mitochondrial division protein 1 (Mdv1) showed strong enrichment across all four comparisons.

**Figure 4:**
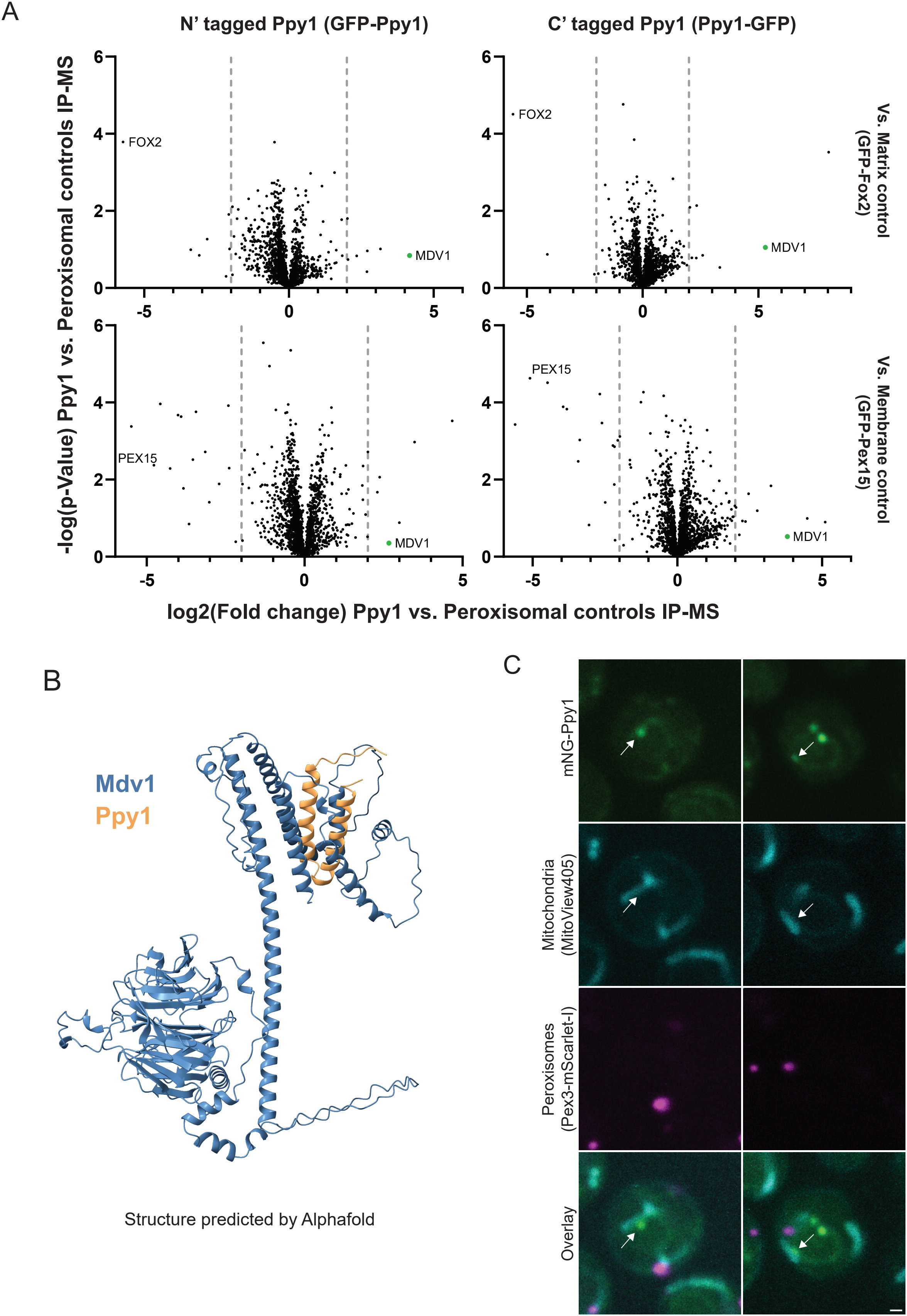
Ppy1 associates with the peroxisomal and mitochondrial fission factor Mdv1. **(A)** Volcano plots showing proteins enriched in a N-terminally or C-terminally GFP-tagged Ppy1 pull-down compared with the peroxisomal GFP-Fox2 matrix control and GFP-Pex15 membrane control, as determined by LC-MS/MS. The *x*-axis represents the log₂ fold change in protein enrichment, and the *y*-axis represents −log(*p*-value). Mdv1 is highlighted in green. The complete IP-MS dataset is provided in Table S5. **(B)** AlphaFold predictions of Mdv1 and Ppy1 structure in a potential complex. **(C)** Representative fluorescence microscopy images of cells expressing mNG-Ppy1 together with mitochondrial (MitoView405) and peroxisomal (Pex3-mScarlet) markers. The two columns show independent examples. Arrows indicate discrete mNG-Ppy1 puncta associated with the mitochondrial network independent of peroxisomal localization. Scale bars 500 nm.

Mdv1 is an adaptor that links the dynamin-related GTPase Dnm1 to the membrane-anchored protein Fis1 in the fission machinery shared by peroxisomes and mitochondria (Tieu and Nunnari 2000; Motley, Ward, and Hettema 2008). In addition to Mdv1, the IP-MS analysis revealed enrichment of multiple proteasomal components, particularly in the N-terminally tagged GFP-Ppy1 analysis. These included Rpn11, a component of the 19S proteasomal regulatory particle, suggesting a potential association between Ppy1 and proteasome-related machinery (Table S5).

To examine whether Ppy1 and Mdv1 could interact directly, we used AlphaFold to model the complex. The model positioned Ppy1 near a helical region of Mdv1, suggesting a possible interaction interface (Fig. 4B). Ppy1 was also positioned near Mdv1 in a model that included the membrane anchor Fis1 (Fig. S6B).

We then used fluorescence microscopy to examine the spatial relationship between Ppy1 and Mdv1 and found that Ppy1 puncta colocalized with Mdv1-positive structures (Fig. S4). Since Mdv1 functions in the fission machinery of both peroxisomes and mitochondria, we further examined whether Ppy1 also localizes to mitochondria. Indeed, Ppy1 puncta were observed at discrete sites along the mitochondrial network, including sites without a detectable peroxisomal signal (Fig. 4C).

Together, these experiments suggest that Mdv1 is an interactor of Ppy1 in both on mitochondria and peroxisomes.

### Ppy1 regulates peroxisome abundance through Mdv1

To further characterize the functional significance of the association between Ppy1 and Mdv1, as well as the interaction with the proteasome observed in the pull downs, we examined whether Ppy1 influences Mdv1 abundance. Indeed, GFP-Mdv1 fluorescence was markedly increased in *Δppy1* cells under both standard growth and nitrogen-starvation conditions (Fig. 5A), and Western blot analysis confirmed a significant, approximately two-fold increase in Mdv1 protein levels relative to the control (Fig. 5B). Importantly, since the N’ tagging of Mdv1 (required for its activity) also resulted in its placement under a constitutive promoter, this regulation is most likely not transcriptional but rather on the protein level itself.

**Figure 5:**
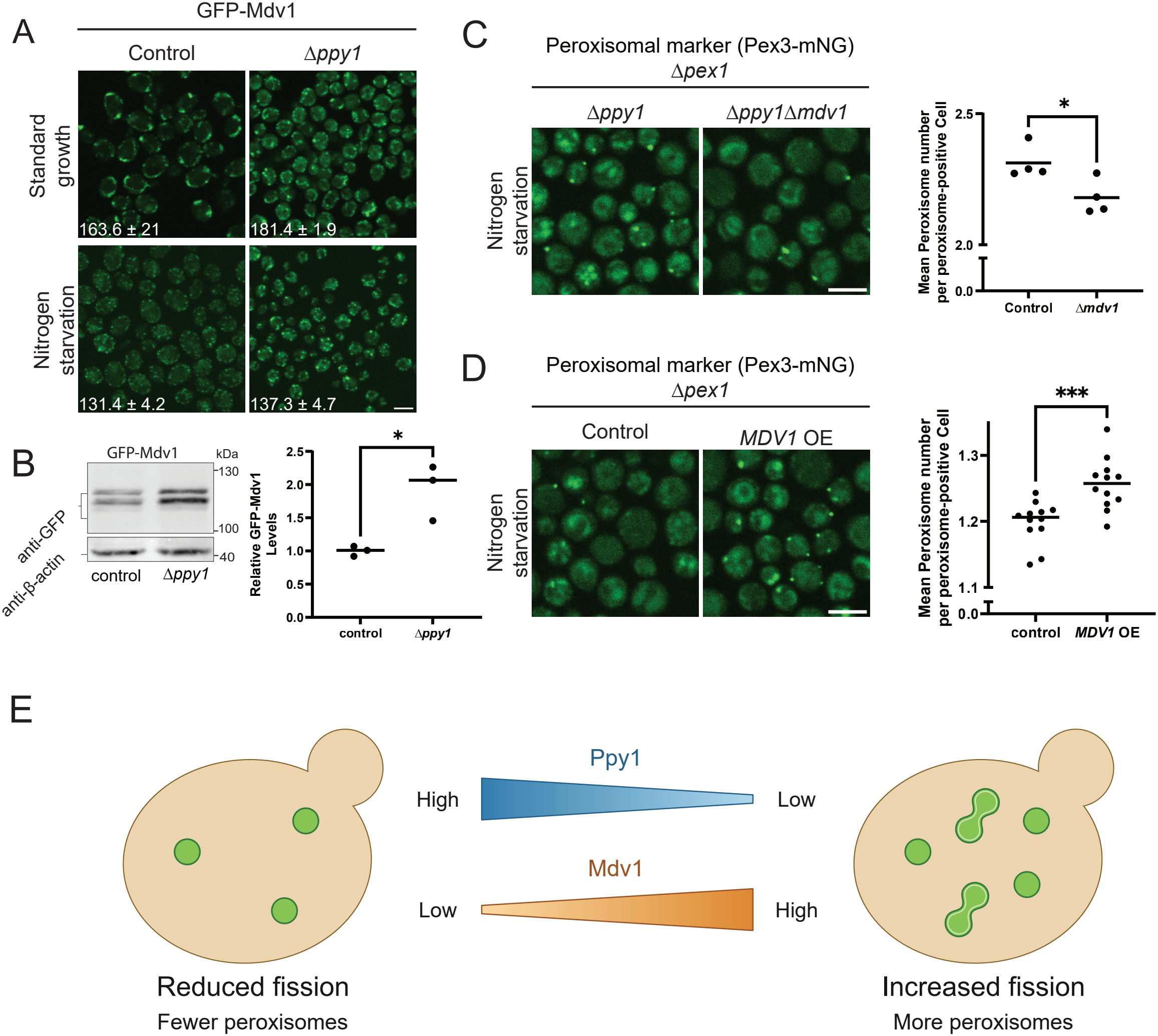
Ppy1 regulates peroxisome abundance by affecting Mdv1 protein levels. **(A)** Representative fluorescence microscopy images of control and *Δppy1* cells co-expressing GFP-Mdv1 following 4 h of growth in standard growth medium (SD complete) or 6 h of nitrogen starvation (SD-N). The values displayed on the images represent mean GFP-Mdv1 fluorescence intensity ± standard deviation (SD) per cell. Scale bar, 5 µm. **(B)** Western blot analysis of GFP-Mdv1 levels in *Δppy1* and control cells. β-Actin served as a loading control. GFP-Mdv1 levels were normalized to β-actin and calculated relative to the control. Quantification from three independent biological replicates is shown. *P* < 0.05, t-test. **(C)** Representative fluorescence microscopy images of control and *Δmdv1* cells, both harboring deletions in *PEX1* and *PPY1* together with a peroxisomal marker Pex3-mNG. Cells were imaged following 6 hours of nitrogen starvation (SD-N). Each point represents the mean number of peroxisomes per peroxisome-positive cell in one well (four wells per strain). *P* < 0.05, t-test. Scale bar, 5 µm. **(D)** Representative fluorescence microscopy images of control and overexpression-Mdv1 cells, both harboring a deletion in *PEX1* together with a peroxisomal marker Pex3-mNG. Cells were imaged following 6 h of nitrogen starvation (SD-N). Each point represents the mean number of peroxisomes per peroxisome-positive cell in one well (twelve wells per strain). *P* < 0.05, t-test. Scale bar, 5 µm. **(E)** Proposed model in which Ppy1 limits Mdv1 protein levels, thereby restraining Mdv1-dependent peroxisomal fission and limiting peroxisome number.

Under standard growth conditions, we observed no clear changes in the protein levels of Mdv1 complex members: Dnm1, Fis1, or Caf4, upon deletion of *PPY1* (Fig. S5A–B). This suggests Ppy1 as a specific regulator of Mdv1 and not the fission complex in its entirety.

We therefore asked whether the increased peroxisome abundance observed for *Δppy1* in our initial *Δpex1* nitrogen-starvation screen is mediated by the higher levels of Mdv1 driving more fission. Indeed, deletion of *MDV1* in the *Δpex1Δppy1* genetic background significantly reduced the number of peroxisomes per peroxisome-positive cell (Fig. 5C).

Moreover, overexpression of *MDV1* in the *Δpex1* background increased peroxisome abundance, phenomimicking *Δppy1*. This further supports a role for elevated Mdv1 levels in the increased peroxisome abundance observed upon loss of Ppy1 (Fig. 5D). Together, these findings support a model in which Ppy1 regulates peroxisome abundance by affecting Mdv1 protein levels and, consequently, the Mdv1-dependent fission machinery (Fig. 5E).

## Discussion

In this study, we used a genome-wide genetic screen to identify previously unknown regulators of peroxisome abundance in *S. cerevisiae*. By combining deletion of *PEX1* with nitrogen starvation, we generated a sensitized condition characterized by low peroxisome abundance facilitating the detection of mutants that counteract peroxisome loss. We selected four candidates for follow-up. We found that Emm1 is a new endosomal protein. Given its endosomal localization, Emm1 may influence peroxisome turnover by affecting the trafficking or availability of proteins involved in pexophagy.

We therefore chose to mechanistically characterize Ppy1 since it emerged as the candidate most closely associated with peroxisomes. Ppy1 is a particularly intriguing candidate because it is a 54-amino-acid microprotein that we showed to be concentrated within a discrete region of the membrane, raising the possibility that it associates with a specialized membrane region or protein complex.

We used pull down assays to uncover which complex Ppy1 might associate with and found an enrichment of Mdv1. Mdv1 functions as an adaptor of the Dnm1-dependent fission machinery shared by peroxisomes and mitochondria (Tieu and Nunnari 2000; Motley, Ward, and Hettema 2008). In this machinery, Fis1 provides a membrane-associated platform, whereas Mdv1 and the partially redundant adaptor Caf4 participate in the recruitment and organization of Dnm1 (Griffin, Graumann, and Chan 2005; Motley, Ward, and Hettema 2008). Unlike Dnm1, which provides the GTPase activity required for membrane scission, Mdv1 functions primarily as an organizing component of the fission complex (Motley, Ward, and Hettema 2008). Our findings suggest that Ppy1 influences this machinery through Mdv1, as loss of *PPY1* increased Mdv1 protein abundance and deletion of *MDV1* reduced peroxisome number in the *Δpex1Δppy1* screening background. Conversely, *MDV1* overexpression phenomimicked *Δppy1* phenotypes. Together, these findings support a model in which Ppy1 limits peroxisome abundance by regulating Mdv1 protein levels (Fig. 5E).

Although the core components of the yeast fission machinery have been extensively characterized, relatively little is known about the mechanisms regulating Mdv1 abundance. Previous work showed that Mdv1 and Caf4 have partially overlapping roles in mitochondrial fission. Expressing Caf4 from the *MDV1* promoter increased Caf4 abundance yet provided only limited compensation for the loss of Mdv1. Reducing Mdv1 expression also reduced the proportion of cells with wild-type mitochondrial morphology. Together, these findings show that Mdv1 and Caf4 are functionally distinct adaptors in mitochondrial fission (Guo et al. 2012). Furthermore, proteome-wide studies have identified Mdv1 ubiquitination, suggesting that its abundance or function may be subject to post-translational regulation (Swaney et al. 2013). However, the mechanisms regulating Mdv1 turnover remain poorly understood.

Microproteins can influence both the activity of individual proteins and the assembly of protein complexes. For example, the micropeptide myoregulin inhibits the calcium pump SERCA (Anderson et al. 2015), and BRAWNIN promotes the assembly of mitochondrial respiratory complex III ( Zhang et al. 2020). In this context, Ppy1 may represent a previously unrecognized regulator of Mdv1 availability, providing an additional level of control over the fission process.

An intriguing observation from the Ppy1 IP-MS analysis was the enrichment of multiple proteasomal components (Table S5). Given that Mdv1 abundance increases in the absence of Ppy1, this raises the possibility that Ppy1 participates in a proteostasis-related mechanism regulating Mdv1 levels. One possibility is that Ppy1 facilitates Mdv1 turnover, thereby limiting its accumulation. However, the enrichment of proteasomal components does not necessarily indicate proteasomal degradation of Mdv1, as proteasome-associated proteins can also exert non-proteolytic functions. Notably, the proteasomal subunit Rpn11, which was enriched in the GFP-Ppy1 pull-downs, has previously been shown to regulate Fis1-dependent mitochondrial and peroxisomal fission independently of its role in proteasome-associated deubiquitination (Hofmann et al. 2009). Together, these observations suggest a potential connection between Ppy1, proteasome-associated proteins, and the regulation of organelle fission. Whether this relationship involves Mdv1 turnover or a non-proteolytic regulatory mechanism remains to be determined.

The predicted association between Ppy1 and Mdv1 provides a further perspective on this potential mechanism. In the AlphaFold model, Ppy1 is positioned near a region of Mdv1 that is distinct from the Fis1-binding interface (Fig. S6; Zhang et al. 2012). This raises the possibility that Ppy1 could associate with Mdv1 while Mdv1 remains bound to Fis1, the membrane-anchored component of the fission machinery. In that scenario, Ppy1 might modulate the abundance, availability, or behavior of Mdv1-containing complexes. Such regulation could provide an additional level of control over the fission machinery without directly interfering with its core assembly. However, whether Ppy1 also affects the assembly or stability of the Fis1–Mdv1 complex remains an open question.

Regulation at the level of adaptor proteins such as Mdv1 may provide a more selective mechanism for fine-tuning organelle fission than directly altering the core membrane-scission machinery. Dnm1 is a central component of the fission machinery shared by peroxisomes and mitochondria, and substantial changes in its activity could therefore have broad consequences for the dynamics of both organelles. Both Mdv1 and Caf4 can recruit Dnm1 (Griffin, Graumann, and Chan 2005; Motley, Ward, and Hettema 2008). Changes in Mdv1 abundance might even be local (ie, organelle specific) and could therefore tune its contribution to fission in specific organelles. The increase in Mdv1 protein levels upon loss of *PPY1* (Fig. 5B) suggests that Ppy1 could influence the availability of these complexes. Instead, Ppy1 may modulate the availability of Mdv1-containing fission complexes rather than completely preventing their assembly or activity. Such regulation could allow cells to maintain basal fission activity while adapting organelle abundance to changing cellular demands.

A similar principle of adaptor-level regulation is observed in mammalian cells. Although Mdv1 and Caf4 lack direct mammalian orthologs, mitochondrial fission is regulated through functionally analogous membrane-associated adaptors, including MFF, MiD49, and MiD51, which recruit and organize the dynamin-related GTPase DRP1/DNM1L (Koirala et al. 2013; Losón et al. 2013). For example, AMPK-dependent phosphorylation of MFF promotes mitochondrial fission in response to energy stress (Toyama et al. 2016), whereas the mitochondrial ubiquitin ligase MARCH5 regulates MiD49 abundance through ubiquitin-dependent degradation (Xu et al. 2016). These examples highlight how adaptor proteins can be regulated through distinct mechanisms, including phosphorylation and protein turnover, providing an additional layer of control over mitochondrial division without necessarily altering the overall abundance of DRP1. Thus, although the individual adaptor proteins differ between yeast and mammals, regulation at the adaptor level may represent a broadly conserved strategy for fine-tuning organelle dynamics.

In yeast, the localization of Ppy1 to peroxisomes and its association with the mitochondrial network together with the role of Mdv1 in fission of both organelles, raise the possibility that Ppy1 also influences mitochondrial dynamics. This possibility remains to be tested.

More broadly, the identification of Ppy1 highlights the potential importance of microproteins in the regulation of organelle dynamics. Because of their small size, microproteins can remain poorly characterized despite having important cellular functions (Jaunbocus et al. 2025). Rather than acting as components of the core machinery itself, such proteins may provide additional regulatory layers by modulating the abundance, localization, or activity of larger proteins and protein complexes. Ppy1 may represent such a regulatory factor, influencing the availability of an established fission adaptor without completely disrupting the core machinery. Thus, our findings expand the regulatory landscape of peroxisome dynamics and highlight how previously uncharacterized microproteins may contribute to the fine-tuning of organelle homeostasis.

## Materials and Methods

### Yeast strains, plasmids and primers

All the strains used in this study are *S. cerevisiae* based on laboratory strain BY4741 (Brachmann et al. 1998). Genetic transformations were performed by the lithium-acetate, polyethylene glycol, and single-stranded DNA method (Gietz and Woods 2006). All the primers used in this study were designed using Primers4Yeast (Yofe and Schuldiner 2014) or constructed manually. Yeast strains, plasmids, and primers are listed in Tables S1, S2, and S3, respectively.

### Yeast growth media

The synthetic medium used in this study contains 6.7 g/L yeast nitrogen base with ammonium sulfate (Conda Pronadisa #1545) and 2% glucose (SD) with a complete amino acid mix (oMM composition, Hanscho et al. 2012). When Geneticin or Hygromycin antibiotics were used, the media contained 1.7 g/L yeast nitrogen base without ammonium sulfate (#1553 Conda Pronadisa) and 1 g/L of monosodium glutamic acid (Sigma-Aldrich, St. Louis, MO, USA #G1626). The strains were selected using a dropout mix (same composition as “SD” above, without the specific amino acid for selection), or with antibiotics at the following concentrations: 500 mg/L Geneticin (G418; Formedium), 500 mg/L Hygromycin B (Hygro; Formedium) and 200 mg/L Nourseothricin (WERNER BioAgents “ClonNat”). Nitrogen starvation media (SD-N) used in this study contains 1.7 g/L yeast nitrogen base without ammonium sulfate (#1553 Conda Pronadisa) and 2% glucose.

### Library preparation

To make the libraries used in the study, we used automated mating, sporulation and selection methods (described in (Cohen and Schuldiner 2011)) using a RoToR bench-top colony arraying instrument (Singer Instruments, UK). For the peroxisomal dynamics screen described in Fig. 1, the query strain is yMS6429 (a strain fitted for automated manipulations, with a deletion of *PEX1* and a peroxisomal marker Pex3-mNG) and the library consists of the combined knockout (KO) (Giaever et al. 2002) and DAmP (Breslow et al. 2008) collections. For the Yor292c colocalization screen described in Fig. S1, the mated strain was yMS7267 (BY4741 strain picked from the N’ SWAT library (Yofe et al. 2016) and validated) and the library of strains was taken from the *TEF2-mCherry* collection (Weill et al. 2018). The library and the query strain were mated (on YPD agar plates), then selected for diploids (on SD -Ura + NAT plates).

### Automated high-throughput fluorescence microscopy

Automated microscopy was used to screen the deletion and DAmP library with yMS6429 (Fig. 1). For this, the library was transferred from 1,536-position agar plates to 384-well polystyrene plates containing the 100 μL selection medium per well of the library (SD(MSG) -Ura +Hygro +G418), and incubated overnight in a Liconic incubator at 30°C. Then, 5 μL of the cells were back-diluted to 384-well plates with 95 μL SD-N. After 6 hours, 50 μL from each well was transferred to a glass-bottomed 384-well microscopy plate (Azenta Life Sciences) coated with Concanavalin A (ConA). After 20 minutes of incubation at 25°C, the plates were washed once with the SD-N medium and imaged.

Automated microscopy was used to screen the library of the punctate *TEF2-mCherry* collection with yMS7267 (Fig. S1). For this, the library was transferred from 384 agar plates to 384-well polystyrene plates containing the 100 μL selection medium per well of the library (SD(MSG) -Ura +NAT), and incubated overnight in a Liconic incubator at 30°C. Then, the cells were back-diluted to 384-well plates with 95 μL SD-Ura. After 4 hours, 50 μL from each well was transferred to a glass-bottomed 384-well microscopy plate (Azenta Life Sciences) coated with Concanavalin A (ConA). After 20 minutes of incubation at 25°C, the wells were washed once with the SD-Ura medium and imaged.

Both screens were imaged using an Olympus IX83 microscope (Olympus) equipped with a spinning-disk confocal scanner unit (CSU-W1, Yokogawa) with a 50 µm pinhole disk, a 60× air objective (NA 0.9), and an ORCA-Flash 4.0 digital camera (Hamamatsu). Images were recorded with 488 nm and 561 nm laser illumination for the green and red channel, respectively. All the steps in the automated imaging process were done by an automated imaging platform EVO freedom liquid handler (TECAN). The microscopy images were cropped, colored, slightly adjusted for brightness/contrast, and analyzed by ImageJ (Schindelin et al. 2012).

### PCR validation

We used colony PCR to verify the intended genetic modifications in the newly constructed yeast strains. Freshly grown yeast cells were picked from agar plates and suspended in PCR tubes containing 50 μL of 20 mM NaOH with 0.1 mg/mL RNase A (Sigma, R6513-50MG). The suspension was then heated at 100 °C for 20 minutes (in a PCR machine) and spun down in a micro-centrifuge for 3 minutes. The supernatant was used as template DNA for the PCR reaction (2 μL), alongside Gotaq Green Master Mix X2 (5 μL, Promega), forward and reverse primers (0.2 μL each from 10μM concentration) (All primers used in this manuscript are listed in Table S3), and DDW up to a final volume of 10 μL. The DNA was amplified using the following thermocycling steps: 98°C for 3 min; 35 cycles of 98 °C for 60 sec, 55°C for 90 sec and 72°C for 30 sec; 72°C for 60 sec. The resulting PCR product was then run on a 1% agarose gel and examined for the correct size of the amplicon. All primers used in this manuscript are listed in Table S3.

### Western blotting

To collect cells for analysis by Western blotting, 12.5 OD_600_ of cells expressing Atg8 tagged with mCherry on a control strain (*Δpex1* with Pex3-mNG) and on strains with the additional background of *Δyor292c, Δyil046w-a, Δfmp42* or *Δccz1*, as well as a negative control (*Δpex1* with Pex3-mNG) without mCherry-Atg8, were grown in 25 mL SD-N for 4 hours.

For analysis of fission machinery protein levels, control (*HO*::NAT) and *Δppy1* cells expressing GFP–Mdv1, mNG–Dnm1, mNG–Fis1, or mNG–Caf4 were grown in SD complete for 4 hours, and 6 OD₆₀₀ units of cells were harvested from each culture.

Cells were collected by centrifugation at 3,000 × *g* for 3 min, transferred to fresh 1.5-mL microcentrifuge tubes, and washed with 1 mL nuclease-free water. Cells were resuspended in 200 µL lysis buffer (8 M urea, 50 mM Tris, pH 7.5, and protease inhibitors from Merck) and lysed by vortexing at high speed with glass beads (Scientific Industries) for 10 min at 4 °C. After addition of 25 µL of 20% SDS, samples were incubated at 45 °C for 15 min. The bottoms of the microcentrifuge tubes were pierced, and the tubes were placed in 5-mL collection tubes and centrifuged at 4,000 × *g* for 10 min at 16 °C to separate the lysates from the beads. The lysates were transferred to fresh 1.5-mL tubes and clarified by centrifugation at 20,000 × *g* for 5 min at 16 °C.

The supernatants were mixed with 4× SDS-free sample buffer (0.25 M Tris, pH 6.8, 15% glycerol, 16% Orange G, and 100 mM DTT) and incubated at 45 °C for 15 min.

Proteins were separated by SDS–PAGE using 12.5% gels for mCherry–Atg8 and 9% gels for GFP–Mdv1, then transferred to 0.45-µm nitrocellulose membranes (Pall Corporation) using the Trans-Blot Turbo Transfer System (Bio-Rad). Membranes were blocked for 1 h at room temperature in SEA BLOCK buffer (Thermo Scientific) diluted 1:5 in PBS and incubated overnight at 4 °C with the appropriate primary antibodies. mCherry–Atg8 was detected with mouse anti-mCherry (Abcam, ab125096, 1:2000), GFP–Mdv1 with anti-GFP (Abcam, ab290, 1:2000), and mNG–Dnm1, mNG–Fis1, and mNG–Caf4 with anti-mNG (Proteintech, 32F6, 1:1000). Actin, detected with anti-actin (Abcam, ab170325, 1:5000), served as the loading control for mCherry–Atg8, GFP–Mdv1, mNG–Dnm1, and mNG–Caf4. Tubulin, detected with antitubulin (Abcam, ab250800, 1:10,000), served as the loading control for mNG–Fis1.

After washing with Tris-buffered saline containing Tween 20 (TBST), membranes were incubated for 1 h at room temperature with the appropriate fluorescent secondary antibodies. The secondary antibodies used were DyLight 800 goat anti-rabbit IgG (Novus Biologicals, NBP1-72954), DyLight 680 goat anti-rabbit IgG (Novus Biologicals, NBP1-72951), DyLight 680 donkey anti-mouse IgG (Novus Biologicals, NBP1-72936), and IRDye 800CW goat anti-mouse IgG (LI-COR, 926-32210). All secondary antibodies were diluted 1:10,000 in TBST containing 5% (w/v) nonfat milk. Membranes were then washed and imaged using an Odyssey infrared scanner (LI-COR). Antibody details are listed in Table S4.

### Manual fluorescence microscopy

The images for panels 1A, 1C, 1D, 5A, 5C, 5D, S1, S3B, and S5A were taken using the VisiScope Confocal Cell Explorer system consisting of an Olympus IX83 microscope and a Zeiss Yokogawa spinning disk scanning unit equipped with a PCO-Edge sCMOS camera controlled by VisiView software (version 3.2). Images were recorded using 488 nm excitation for the green channel (GFP or mNG), 561 nm excitation for the red channel (mScarlet or mCherry), and 405 nm excitation for the blue channel (MitoView 405). Images were acquired using 60× air (NA 0.9), 60× oil-immersion (NA 1.4), or 100× oil-immersion (NA 1.3) objectives.

The images for panels 2C, 3A, 3C, 4C, S2, and S4 were taken with SoRa microscopy, using an Olympus IXplore SpinSR system, composed of an Olympus IX83 inverted microscope scanning unit (SCU-W1) in addition to a high-resolution spinning disk module (Yokogawa CSU-W1 SoRa confocal scanner with double microlenses and 50 μm pinholes), operated by cellSens (version 3.1). For Fig. 2C, discrete mCherry–Atg8 puncta were counted manually in 100 cells selected from each of nine fields of view per strain (900 cells per strain). Diffuse vacuolar fluorescence was excluded from the counts.

### Peroxisome biogenesis assay

All *S. cerevisiae* strains used in this study were derived from the BY4741 background. The modified strains expressed the peroxisomal fluorescent marker mCherry-SKL and carried a galactose-inducible *PEX3* allele (*P*GAL1-*PEX3*). The strains included individual deletions of *PPY1*, *PEX12*, and a control strain carrying an integration at the *HO* locus. An unmodified BY4741 strain was also included.

Cells were grown in glucose-containing synthetic defined medium with monosodium glutamate as the nitrogen source (SD-MSG), lacking leucine and supplemented with G418 and nourseothricin (NAT), at 30 °C for two consecutive overnight periods. Cultures were transferred into fresh selective medium daily, and optical density at 600 nm (OD_600_) was monitored to maintain cultures below an OD_600_ of 1.

On the day of imaging, OD_600_ was measured, and cells were loaded into concanavalin A (ConA)-coated imaging chambers and centrifuged to facilitate attachment. After 30 minutes, cells were washed twice with water to remove residual glucose and unattached cells. Complete synthetic medium containing galactose (S-Gal complete) was then added to induce *PEX3* expression.

Time-lapse fluorescence microscopy was performed at room temperature using a VisiScope Confocal Cell Explorer system consisting of an Olympus IX83 microscope equipped with a Zeiss Yokogawa spinning-disk scanning unit and a PCO-Edge sCMOS camera, controlled by VisiView software. Images were acquired at a single focal plane using a 60X objective and 561 nm excitation every 30 minutes for 6 hours. Nine fields of view were imaged per strain in one independent experiment. Peroxisome formation was monitored by following the appearance of mCherry-SKL fluorescent puncta over time. Fluorescent puncta were detected using ScanR analysis software (version 3.2), and the resulting data were analyzed using R and GraphPad Prism.

### Plasmid construction

Plasmids for the expression of tagged Ppy1 variants were generated using restriction-free (RF) cloning (van den Ent and Löwe 2006; Unger et al. 2010) and sequence-verified by Plasmidsaurus (Cologne, Germany). To generate pMS1794, the full-length *PPY1* coding sequence was amplified from *S. cerevisiae* genomic DNA and cloned into pMS1567 (laboratory plasmid collection), replacing the sequence encoding the last 10 amino acids of Ppy1 to generate an N-terminally sfGFP-tagged full-length Ppy1. To generate pMS1795, the sequence encoding the first 44 amino acids of Ppy1 was amplified from *S. cerevisiae* genomic DNA and cloned into pMS1567, generating a construct in which sfGFP is flanked by the first 44 and the last 10 amino acids of Ppy1. To generate pMS1836, the uracil auxotrophic selection marker and TEF terminator were amplified from pMS1190 and cloned into pMS1573 (both from the laboratory plasmid collection), replacing the NAT–ADH1 terminator cassette. The resulting vector enables N-terminal tagging with ymNG under the control of the GAP promoter. All primers used for plasmid construction are listed in Table S3.

### Immunoprecipitation and LC–MS/MS sample preparation

Cell pellets from a total of ∼ 6 OD_600_ were resuspended in 400 μL of lysis buffer (150 mM NaCl, 50 mM Tris–HCl pH 8.0, 5% Glycerol, 1% digitonin (Sigma, #D141), 1 mM MgCl2, protease inhibitors (Merck, #539134), benzonase (Sigma, #E1014)). The cell suspension was then transferred to a 2 mL FastPrep™ tube (lysing matrix C, MP Biomedicals) and lysis was carried out by 6 × 1 min maximum speed cycles on a FastPrep-24™ cell homogeniser (MP Biomedicals), with the samples being returned to ice for 5 min between each cycle. Lysates were cleared at 16,000 g for 10 min at 4°C, and the supernatant was transferred to a fresh microcentrifuge tube. Samples were incubated for 1 h at 4°C on an overhead rotator with 40 μL of GFP-Trap beads (Chromotek, gta-20). The beads were washed twice with 200 μL of digitonin wash buffer (150 mM NaCl, 50 mM Tris–HCl pH 8.0, 1% digitonin) and then four times in basic wash buffer (150 mM NaCl, 50 mM Tris–HCl pH 8.0) before being incubated with 50 μL elution buffer (2 M urea, 20 mM Tris–HCl pH 8.0, 2 mM DTT and 0.5 μL trypsin (0.5 μg/μL, Promega, #V5111)) per sample for 90 min. The eluate was removed from the beads and collected in a fresh microcentrifuge tube. 50 μL alkylation buffer (2 M urea, 20 mM Tris–HCl pH8.0, 50 mM iodoacetamide (IAA)) was then added to the beads and incubated for 10 min. This buffer was also removed from the beads and combined with the first eluate. Finally, the beads were washed with 50 μL urea buffer (2 M urea, 20 mM Tris–HCl pH 8.0) for another 10 min, and again, the buffer was removed and combined with the above mixture. All elution steps were carried out at room temperature (RT) in the dark with shaking (1,400 rpm). The eluted mixture (150 μL total volume) was incubated overnight at RT in the dark at 800 rpm. The following morning 1 μL 0.25 μg/μL trypsin was added to each sample and incubated for a further 4 hours at RT in the dark at 800 rpm.

The digestions were stopped by addition of trifluroacetic acid (1% final concentration). Following digestion, peptides were desalted using Oasis HLB, μElution format (Waters, Milford, MA, USA). The samples were then vacuum dried and stored in -80°C until further analysis.

### Liquid chromatography

ULC/MS grade solvents were used for all chromatographic steps. Each sample was loaded using a nano-Ultra Performance Liquid Chromatography (Acquity M Class; Waters, Milford, MA, USA). The mobile phase was: A) H2O + 0.1% formic acid and B) acetonitrile + 0.1% formic acid. Desalting of the samples was performed online using a reversed-phase Symmetry C18 trapping column (180 µm internal diameter, 20 mm length, 5 µm particle size; Waters). The peptides were then separated using a T3 HSS nano-column (75 µm internal diameter, 250 mm length, 1.8 µm particle size; Waters) at 0.35 µL/min. Peptides were eluted from the column into the mass spectrometer using the following gradient: 5% to 30%B in 53 min, 30% to 90%B in 5 min, maintained at 90% for 6 min and then back to initial conditions (Elinger, Gabashvili, and Levin 2019).

### Mass spectrometry

The nanoUPLC was coupled online through a nanoESI emitter (10 μm tip; Fossil, Spain) to a Quadrupole Orbitrap mass spectrometer (Exploris 480, Thermo Scientific) using the FlexIon nanoESI source (Thermo Scientific). Data was acquired in data dependent acquisition (DDA) mode, using a 2 sec cycle time. MS1 resolution was set to 120,000 (at 200m/z), mass range of 375-1500m/z, AGC of 200% and maximum injection time was set to Auto. MS2 resolution was set to 15,000, quadrupole isolation 1.6m/z, AGC of 75%, dynamic exclusion of 40sec and maximum injection time was set to Auto (Elinger, Gabashvili, and Levin 2019).

### Data processing and analysis

The raw data was processed with FragPipe v23.1. The data was searched with the MSFragger search engine v4.3 against the *S. cerevisiae* protein database downloaded from Uniprot.org, (downloaded on January 2025, 6060 entries), appended with the PPY1 sequence and common lab protein contaminants. Enzyme specificity was set to trypsin and up to two missed cleavages were allowed. Fixed modification was set to carbamidomethylation of cysteines and variable modification was set to oxidation of methionines, and protein N-terminal acetylation. Results were filtered for 1% false discovery rate at the PSM and protein level by Fragpipe (Kong et al. 2017). Quantification was done using the embedded IonQuant tool (Yu, Haynes, and Nesvizhskii 2021), version 1.11.11, based on unique peptides, including normalization and match between runs. The quantitative comparisons were calculated using Perseus v1.6.2.3 (Tyanova and Cox 2018). Proteins having at least 2 valid values after logarithmic transformation in at least one experimental group were considered quantified. For statistical calculations missing values were replaced by random values from a normal distribution using the Imputation option in Perseus (width 0.3, downshift 1.8). A Student’s t-Test, after the logarithmic transformation, was used to identify significant differences between the experimental groups, across the biological replica. Fold changes were calculated based on the ratio of geometric means of the different experimental groups.

All proteomics data have been deposited to the ProteomeXchange Consortium (Deutsch et al. 2026) via the PRIDE (Perez-Riverol et al. 2025) partner repository with the dataset identifier PXD086753 and 10.6019/PXD086753.

### AlphaFold structural modeling

Protein structure predictions were performed using AlphaFold 3 (Abramson et al. 2024). Structural predictions were generated for the Ppy1–Mdv1, Mdv1–Fis1, and Mdv1–Fis1–Ppy1 protein complexes. Structural alignment, as well as all visualizations were carried out using ChimeraX version 1.11 (UCSF).

## Acknowledgements

We thank Dr. Ofir Klein and Lior Peer for sharing valuable plasmids. We thank Mor Angel, Lior Peer and Noga Preminger for critical reading of the manuscript.

## Contributions

Conceptualization: O.B., E.Z., E.H.H., M.S.

Data curation: M.K.

Formal analysis: O.B., M.K.

Funding acquisition: E.H.H., E.Z., M.S.

Investigation: O.B., H.M., S.T., Y.P., M.K.

Methodology: Y.A., M.K.

Supervision: E.Z., M.S., E.H.H.

Visualization: O.B.

Writing – original draft: O.B., M.S.

Writing – review & editing: O.B., R.V., H.M., Y.A., M.K., E.Z., M.S.

## Funding

The robotic system in the Schuldiner lab was purchased through the kind support of the Blythe Brenden-Mann Foundation. M.S. is Incumbent of the Dr Gilbert Omenn and Martha Darling Professorial Chair in Molecular Genetics. Work on Peroxisomes in the Schuldiner lab is funded by an ISF grant (914/22) and a Knell family foundation internal grant. The collaborative work between the Hettema and Schuldiner labs was supported by a UK-Israel binational collaborative grant (2021 /134331).

**Figure S1: A high content screen identifies Yor292c(Emm1) enrichment at endosomal compartments.** Fluorescence microscopy analysis of GFP-Yor292c localization relative to a panel of organelle markers tagged with mCherry. GFP-Yor292c showed strong colocalization with the endosomal markers Vps21 and Vps27 and with the vacuolar membrane markers Vma2 and Ypt7 (Full colocalization). GFP–Yor292c also showed partial overlap with the peroxisomal markers Pex3 and Pex11 and the mitochondrial markers Fzo1 and Gem1 (Partial signal overlap). No apparent colocalization was observed with markers of the Golgi (Sec27 and Pmr1), lipid droplets (Tgl3 and Dga1), nucleus (Ynl035c and Mdn1), or endoplasmic reticulum (Scs2 and Emc6) (No localization). Scale bar, 5 µm.

**Figure S2: Distinct sub-peroxisomal localization patterns of peroxisomal proteins.** Representative fluorescence microscopy images illustrating distinct localization patterns of peroxisomal proteins relative to the peroxisomal membrane markers Pex3-mScarlet or Pex3-mCherry as controls for the subcompartment assay in Figure 3C. GFP-Pxp1 represents a peroxisomal matrix protein, GFP-Gyp8 represents a peroxisomal membrane protein, and GFP-Ady3 displays a restricted, compartmentalized distribution at the peroxisomal membrane. Scale bar, 5 µm.

**Figure S3: Loss of Ppy1 does not alter peroxisome biogenesis or Atg36 localization (A)** Quantification of the percentage of peroxisome-positive cells following Pex3 induction in *Δppy1*, control, and *Δpex12* strains. Cells were analyzed at the indicated time points after *PEX3* induction. The kinetics of peroxisome appearance were similar in *Δppy1* and control cells, whereas the *Δpex12* strain served as a peroxisome-biogenesis-defective control. Data represents the mean ± standard deviation (SD) from nine fields of view per strain **(B)** Representative fluorescence microscopy images of *Δppy1* and control cells expressing Atg36-GFP following 6 h of nitrogen starvation (SD-N). No marked difference in Atg36-GFP localization was observed between control and *Δppy1* cells. Scale bar, 5 µm.

**Figure S4: Ppy1 puncta colocalize with Mdv1-positive structures.** Representative fluorescence microscopy images of colocalization of mNG-Ppy1 with mScarlet-Mdv1. Scale bar, 500 nm.

**Figure S5: Loss of Ppy1 does not alter the abundance of other components of the organelle fission machinery (A)** Representative fluorescence microscopy images of control and *Δppy1* cells expressing mNG-Dnm1, mNG-Fis1, or mNG-Caf4 grown in SD complete medium. No apparent differences in fluorescence intensity or subcellular distribution were observed following *PPY1* deletion. Values displayed on the images represent mean fluorescence intensity ± standard deviation (SD). Scale bar, 5 µm. **(B)** Western blot analysis of Dnm1, Fis1, and Caf4 protein levels in control and *Δppy1* cells grown in SD complete medium. Quantification of protein levels normalized to the loading control and expressed relative to control cells is shown. No significant differences in protein abundance were detected following *PPY1* deletion.

**Figure S6: AlphaFold structural predictions of the Mdv1–Fis1 complex with and without Ppy1 (A)** AlphaFold-predicted structure of the Mdv1–Fis1 complex. **(B)** AlphaFold-predicted structure of the Mdv1– Fis1–Ppy1 complex, illustrating the potential association of Ppy1 with Mdv1 in the presence of Fis1.

